# Sub-lethal metabolic suppression by low-dose carbon monoxide in human brain and vascular cells: a hierarchical Bayesian dose-response analysis

**DOI:** 10.64898/2026.11.28.767807

**Authors:** Megan Hird, Prachi Stafford, Alexander G. Fletcher, Mari Herigstad

## Abstract

Carbon monoxide (CO) is both a common environmental and occupational toxicant and an endogenous signalling molecule, yet the cellular effects of low-level exposure - the regime most relevant to public health - remain poorly characterised and are difficult to detect with conventional endpoint testing. We assessed the response of human brain-derived and vascular cells (U87 glioblastoma, SH-SY5Y neuroblastoma, primary astrocytes and primary umbilical vein endothelial cells) to CO across a dose ladder spanning from below to well above occupational exposure limits (0–400 ppm, 24 h), measuring apoptosis and viability by Annexin V/propidium iodide flow cytometry and metabolic activity by resazurin reduction, and analysing the data within a hierarchical Bayesian dose-response framework that pools across cell lines and admits non-monotonic responses. Low-level CO produced a dose-dependent, saturating suppression of metabolic activity, reducing it to 0.57-0.64 of the unexposed (0 ppm) control by 20 ppm (the UK 8-hour occupational exposure limit) and to around half by 40 ppm, with no detectable change in apoptosis or viability (the modelled dead fraction moved by at most ∼1 percentage point across the range). Total cellular protein was unchanged across dose in all lines, indicating that the decline reflects suppression of per-unit metabolic activity rather than loss of cell number, consistent with the unchanged viability. Low-level CO therefore exerts a sub-lethal metabolic effect on human brain cells at concentrations near occupational limits - one that survival-based endpoints miss, and whose detection requires metabolic readouts and dose-response modelling that admits non-monotonic responses.

**Graphical abstract:** 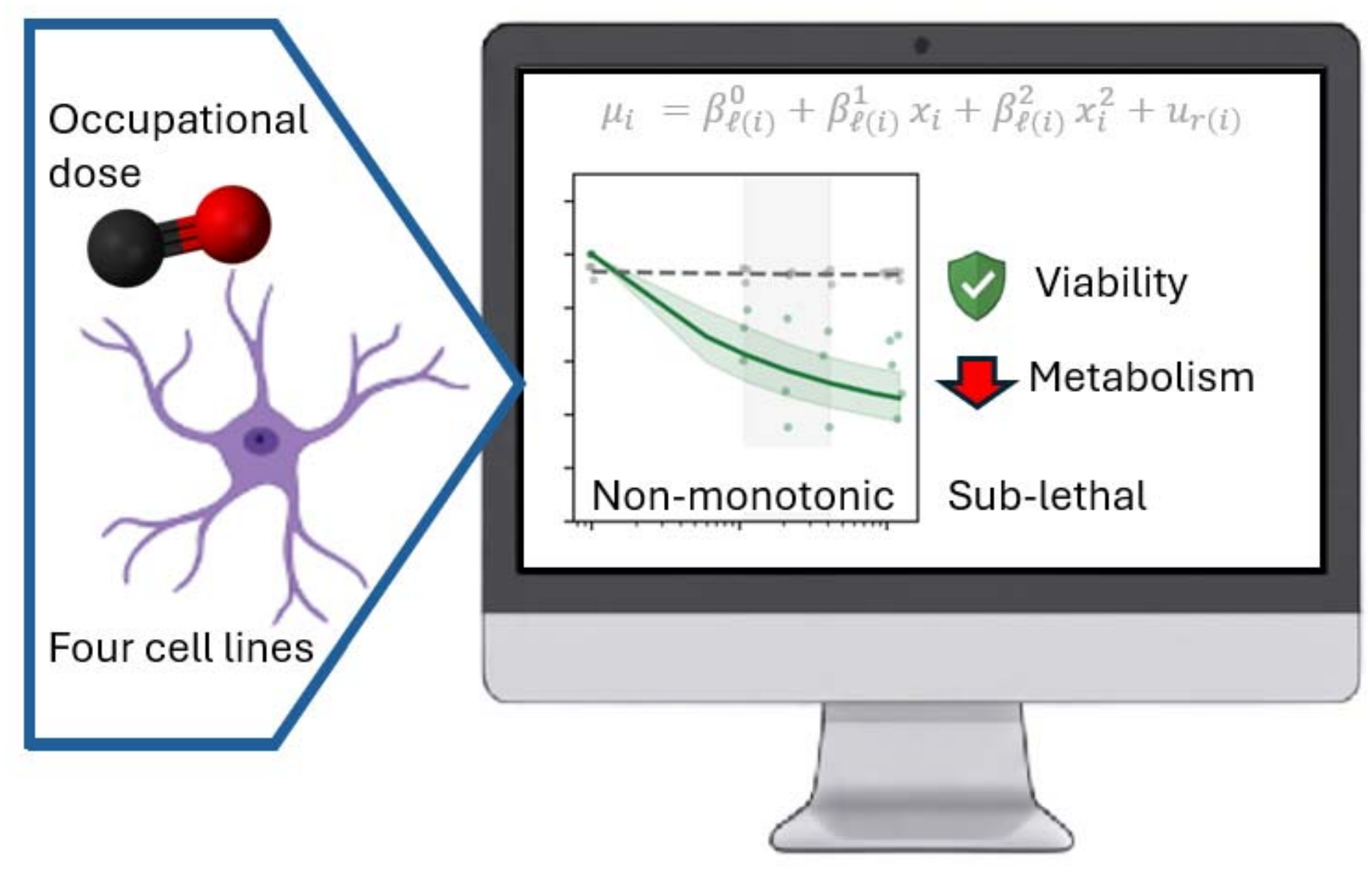

## INTRODUCTION

Carbon monoxide (CO) is a colourless, odourless gas that is lethal in large doses and remains one of the most common causes of fatal poisoning worldwide (Rose et al., 2017). It is also produced endogenously and acts as a signalling molecule, with physiological roles in vascular tone, neurotransmission and cytoprotection (Motterlini & Otterbein, 2010; Verma et al., 1993). While the acute toxicity of high-concentration exposure is well characterised and clinically familiar, much less is known about the consequences of chronic or intermittent exposure to the low concentrations most relevant to environmental and occupational settings (Amitai et al., 1998; Bendell et al., 2020; Matias et al., 2024). Such low-level exposures are widespread - arising from ambient air pollution, tobacco smoke and incomplete combustion in the home and workplace (Penney et al., 2010; Place et al., 2025) - so that even modest cellular effects could carry a substantial public-health burden.

The canonical mechanism of CO toxicity is the formation of carboxyhaemoglobin and the consequent impairment of oxygen delivery, producing systemic tissue hypoxia (Rose et al., 2017). This account is, however, incomplete at the cellular level. CO binds directly to the haem centres of numerous proteins beyond haemoglobin, notably cytochrome c oxidase (complex IV of the mitochondrial electron transport chain), where it can inhibit respiration independently of oxygen delivery (Chin et al., 2007; Rose et al., 2017). CO exposure also perturbs cellular redox balance and reactive oxygen species signalling, can stabilise hypoxia-inducible factor (HIF-1α) to elicit a “pseudo-hypoxic” transcriptional response, and engages signalling pathways including soluble guanylate cyclase/cGMP and p38 MAPK (Chin et al., 2007; Otterbein et al., 2000; Verma et al., 1993). The cellular actions of CO are therefore not reducible to oxygen displacement, and include direct effects on mitochondrial and metabolic function that may arise at concentrations well below those required to cause overt hypoxic injury.

A further complication is that CO’s cellular effects are frequently biphasic. At low concentrations CO is widely reported to be cytoprotective and anti-apoptotic - effects of therapeutic interest and attributed to the haem oxygenase-1/CO axis and to signalling through cGMP and MAPK pathways - whereas higher concentrations impair respiration and promote cell death (Motterlini & Otterbein, 2010; Otterbein et al., 2000; Ryter et al., 2006). Two consequences follow for the study of low-level exposure. First, dose-response relationships need not be monotonic (steadily increasing or decreasing with dose), so effects inferred only at the extremes, or assumed to increase with dose, may be mischaracterised. Second, and more fundamentally, the absence of a change in cell viability cannot be equated with the absence of an effect: CO may perturb metabolic function sub-lethally, leaving the cell viable but altered. Distinguishing such sub-lethal metabolic effects from overt cytotoxicity requires metabolism and cell death to be measured together and interpreted jointly, rather than in isolation.

The central nervous system is particularly vulnerable to disturbances of oxygen and energy metabolism, and low-level CO exposure has been associated with neurological and neurocognitive effects (Amitai et al., 1998; Bendell et al., 2020; Chen et al., 2013; Rose et al., 2017; Wilson & Herigstad, 2024). Yet the cellular basis of these effects in human brain cells, at the low and occupationally relevant concentrations at issue, remains sparsely characterised.

Progress is constrained not only experimentally but analytically. Detecting small effects against biological variability is inherently difficult, and standard analyses - condition-by-condition significance testing, applied to proportions or normalised endpoints and often assuming monotonic dosing - discard information about dose-response shape, neglect the compositional nature of cytometric data and the nested structure of biological and technical replicates, and are poorly powered for the subtle, potentially non-monotonic effects expected at low doses. A framework that models the full dose-response, pools information across related cell types, propagates uncertainty and represents the structure of the data explicitly is better suited to answer the question - and, where no effect is seen, can say how large an effect the data rule out – turning a negative result into an informative bound rather than an inconclusive one.

Here we characterise the response of a panel of human brain-derived and vascular cells (transformed and primary) to CO across a 0-400 ppm, 24 h dose ladder, measuring metabolic activity, apoptosis and viability and analysing them jointly in a hierarchical Bayesian dose-response framework that pools across cell lines and admits non-monotonic responses (**Figure 1**). We find that low-level CO produces a dose-dependent suppression of metabolic activity decoupled from any detectable change in apoptosis or viability, at concentrations near occupational limits: a sub-lethal metabolic effect rather than overt cytotoxicity.

**Figure 1.**
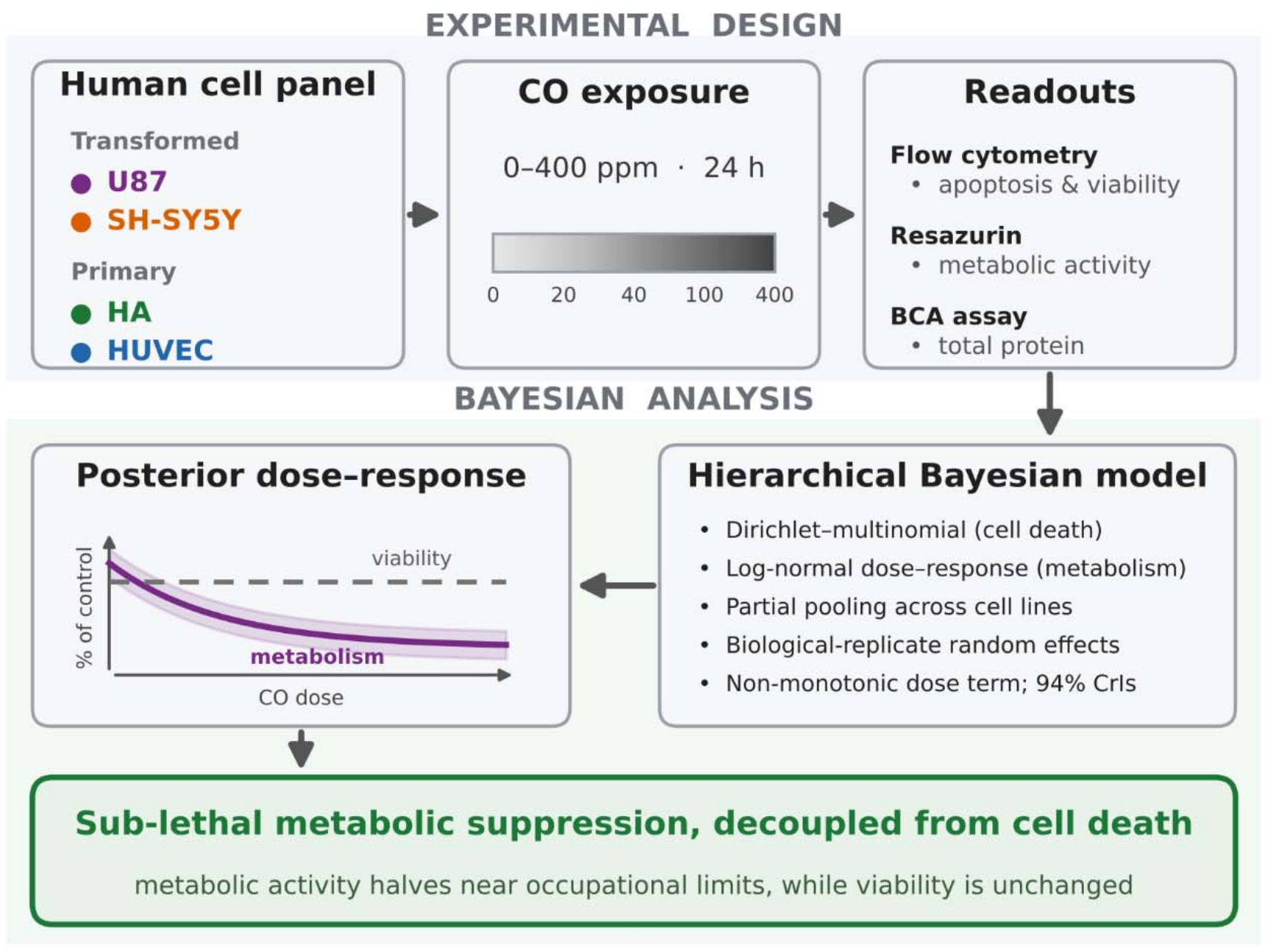
Overview of the experimental design and analysis. Four human cell lines - two transformed (U87 glioblastoma, SH-SY5Y neuroblastoma) and two primary (HA astrocytes, HUVEC umbilical vein endothelial cells) - were exposed to carbon monoxide across a 0-400 ppm ladder for 24 h in modified Don Whitley chambers with CO-equilibrated media (the 20 ppm UK workplace exposure limit is indicated; 400 ppm was excluded from the primary analysis). Three readouts were collected - apoptosis and viability by Annexin V/propidium iodide flow cytometry, metabolic activity by resazurin reduction, and total protein by BCA assay - and analysed jointly in a hierarchical Bayesian dose-response framework (Dirichlet-multinomial composition model for the flow data; log-normal dose-response for resazurin, expressed per µg protein; partial pooling across cell lines, biological-replicate random effects and a non-monotonic dose term), yielding posterior dose-response estimates with credible intervals and the metabolic-death decoupling. *Alt text:* A workflow schematic - a four-line cell panel, a CO dose ladder, three assay readouts, a hierarchical Bayesian model, and the resulting finding that metabolic activity falls while viability remains flat.

## METHODS

### Cell lines and culture

Four human cell lines were studied, spanning transformed and non-transformed origin (**Table 1**): U87-MG glioblastoma (ECACC 89081402; used below passage 35), SH-SY5Y neuroblastoma (ECACC 94030304; passages 19-23), primary human astrocytes (HA; ScienCell 1800; passages 8-11) and primary human umbilical vein endothelial cells (HUVEC; Thermo Fisher/Gibco C0035C; passages 3-10). U87 and HA provide a lineage-matched astrocytic pair differing in transformation status; SH-SY5Y and HUVEC extend the panel to neuronal and vascular cell types. All cells were maintained at 37 °C, 5% CO2, passaged at ∼80% confluency and used at the passages above. U87 and SH-SY5Y cells were maintained in complete Dulbecco’s Modified Eagle Medium (DMEM with GlutaMax; Thermofisher/Gibco 10566016; 10% Fetal Bovine Serum; Thermofisher/Gibco A5256701). HUVEC cells were maintained in supplemented human large vessel endothelial cell basal medium (HLVEM; Thermofisher/Gibco M200500; Large Vessel Endothelial Supplement; Thermofisher/Gibco A1460801) and HA maintained in supplemented astrocyte growth medium (AGM; Cell Applications inc. 821-500; HA Growth Supplement; Cell Applications Inc. 821-GS). SH-SY5Y were used in the undifferentiated state and, for the reasons given under *Apoptosis and viability*, contributed metabolic (resazurin) data only.

**Table 1.**
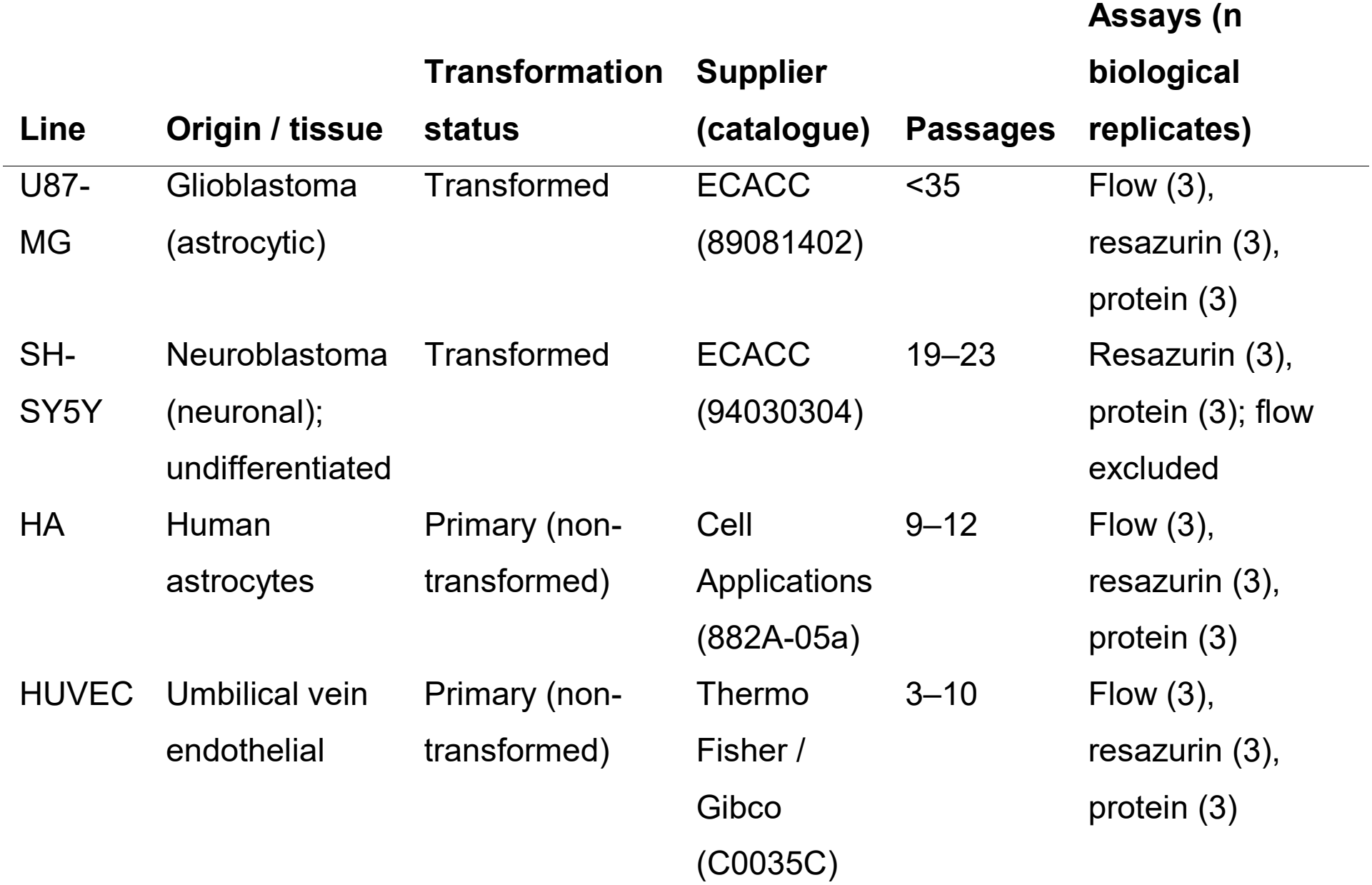
Human cell lines used in the study. Origin, transformation status, supplier and catalogue number, passage range, and the assays each line contributed (with the number of biological replicates). SH-SY5Y contributed metabolic (resazurin) and protein data only; its flow-cytometry death readout was excluded as a harvest artefact (see *Methods*).

### Carbon monoxide exposure

CO exposure was delivered by incubating plates and flasks in modified Don Whitley chambers, following the group’s incubation-box approach based on Matias et al. (2024) and described in Garner et al. (2026). Culture medium was allowed to equilibrate with CO for 24 h before addition to the cells; the chamber was then dosed with the same CO concentration and the cells incubated for a further 24 h at 37 °C. Nominal gas-phase exposures were 0 (normoxic control), 10, 20, 40, 100, 120 and 400 ppm CO in air. For context, the current UK workplace exposure limits for CO are 20 ppm (8-h TWA) and 100 ppm (15-min STEL), so the ladder spans from below the long-term occupational limit to acutely hazardous concentrations. Exposures are reported as nominal gas-phase concentrations; delivered/dissolved dose and carboxyhaemoglobin-equivalent were not characterised, as no haemoglobin is present in culture.

### Metabolic activity

Metabolic activity was measured by resazurin reduction. Resazurin (the active reagent of the commercial alamarBlue assay) was used as resazurin sodium salt (Sigma-Aldrich R7017). For each biological replicate, cells from a single ∼80% confluency flask were plated at 10,000 cells/well in 12 wells in a 96-well plate and incubated at 37 °C, 5% CO2 for 24h to allow them to adhere. Following 24 h CO exposure, six wells per condition received resazurin and six matched wells received none (media-only controls). Plates were incubated a further 3 h in air to allow reduction, and fluorescence intensity read at 530ex/590em (CLARIOstar microplate reader, BMG Labtech).

### Apoptosis and viability

Apoptosis and viability were assessed by the dead cell apoptosis kits with Annexin V / propidium iodide (PI) for flow cytometry (Thermofisher V13241) resolving four populations - viable (Annexin V-/PI-), early apoptotic (Annexin V+/PI-), late apoptotic (Annexin V+/PI+) and necrotic (Annexin V-/PI+) - alongside a separate live/dead viability gate, with approximately 12,000 events acquired per well. Single-stain and unstained controls were used for compensation and gating; staurosporine was included as a positive control for apoptosis. Flow data were obtained at three biological replicates each for U87, HA and HUVEC, seeded at 1x10^6^ prior to treatment. To avoid losing dead or dying cells during processing, all fractions were pooled at harvest: the culture supernatant (containing detached and floating cells), the PBS wash, and the trypsinised adherent cells were combined before staining. SH-SY5Y was excluded from the death analysis: its untreated cultures showed high, dose-independent death (around half the cells including in the air control condition) that persisted across reanalysis and a fresh vial, consistent with a harvest artefact in this fragile line rather than a CO effect, so it was retained only as a metabolic line. The stained cells were measured via the Cytoflex Flow cytometer (Beckman Coulter) and analysed using FlowJo™ Version 11 (BD Life Sciences).

### Protein normalisation

To distinguish a reduction in metabolically active biomass from suppression of per-unit metabolic activity, total cellular protein was quantified by bicinchoninic acid (BCA) assay (Thermofisher 23227) at 562nm via the CLARIOstar microplate reader (BMG Labtech) in the adherent cell population (dead cells detach and are removed during washing) for all four lines. Protein was measured across three biological replicates per line, at two dilutions against a bovine serum albumin standard curve, and used to express metabolic activity per µg protein. As for the metabolic data, each line was analysed relative to its own 0 ppm control.

### Resazurin data processing

Each treated well was background-corrected as corrected FI = raw FI − mean(media-only FI, same run) − mean(resazurin+PBS blank FI, same plate), i.e. subtracting both the cellular autofluorescence (cell-containing, no-resazurin wells) and the reagent background (resazurin in PBS, no cells). Three biological replicates were obtained from separate flasks at different passages (e.g. HUVEC P8/P7/P9), each with six technical wells (one outlier excluded from analysis). The resazurin+PBS blank was estimated from six wells per plate for the transformed-line plates and two wells per plate for the primary-line plates. As the raw signal scales differed between the two plate sets, resazurin data are analysed as within-line responses relative to each line’s own 0 ppm control rather than as absolute values (see *Statistical analysis*).

### Statistical analysis

In plain terms, our statistical approach fits the whole dose-response curve for each cell line at once, rather than comparing each dose with the control one at a time, and lets the cell lines share statistical information, so the estimates stay stable when data are limited. Every quantity is reported as a range of plausible values (a credible interval) rather than a single number, and the method allows the response to rise or fall with dose rather than fixing its direction in advance.

All analyses used hierarchical Bayesian models fitted in PyMC 5.28.5 (Abril-Pla et al., 2023) with the No-U-Turn sampler (Hoffman & Gelman, 2014). Dose entered through the transform x= log_10_(d+ 1) - x, where d is the nominal CO concentration (ppm) and x is the mean of log_10_(d+ 1) over the distinct doses; each dose–response was a quadratic in x, so that saturating and non-monotonic shapes are admitted rather than assumed. Cell lines were partially pooled through hierarchical priors and biological replicates entered as random effects. The 400 ppm condition, which behaved anomalously across assays, was excluded from the primary fits and considered separately. Because reagent and signal scales differed between the primary- and transformed-line plates, metabolic responses were analysed relative to each line’s own 0 ppm control.

### Metabolic activity

In this step we estimate how metabolic activity changes with CO dose for each cell line, expressed relative to that line’s own untreated control, while allowing for differences between biological repeats. For well i from line ℓ(i) and biological replicate (passage) r(i), the background-corrected fluorescence M_i_ was modelled on the natural-log scale,

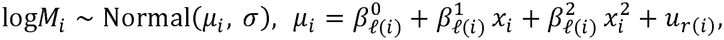

with non-centred hierarchical line coefficients 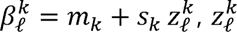 ∼ Normal(0,1), and replicate offsets u_r_ = σ_rep_ z_r_, z_r_ ∼ Normal(0,1). Priors were weakly informative:

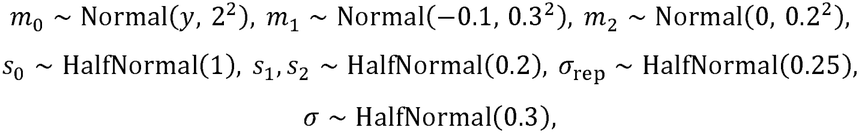

where y is the grand mean of logM. On the log scale these are deliberately broad: an intercept standard deviation of 2 spans roughly a 50-fold range, comfortably covering the ∼10-fold differences in raw signal between plates, while the slope and variance-component scales of 0.2–0.3 correspond to multiplicative factors of about 1.2–1.4, permitting substantial but not extreme dose effects and between-group variation; the linear term is centred only slightly negative (m_1_ = -0.1) to encode a mild prior expectation of decline. Metabolic activity was reported relative to control, 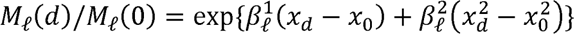, and, where protein was available, additionally per µg total protein.

### Cell death

Next we estimate how the proportions of live, early-apoptotic, late-apoptotic and necrotic cells shift with CO dose, so we can tell whether CO actually increases cell death. For well i the four Annexin V/PI counts y_i_ = (live,early,late,necrotic) with total n_i_ were modelled as a Dirichlet-multinomial with live as the reference category,

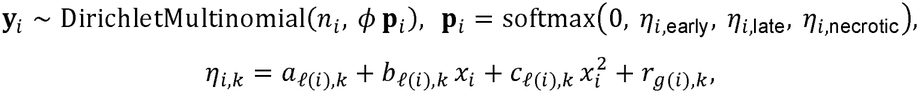

for each non-reference category k, with the live logit fixed at 0. Coefficients had non-centred hierarchical priors across lines (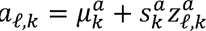, and likewise for b and c), and 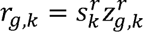 was a replicate-level logit offset (group g = line × dose × duration × biological replicate) capturing extra-multinomial dispersion alongside the concentration ϕ. Priors:

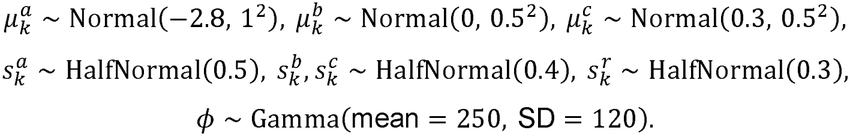

The intercept mean of -2.8 on the multinomial-logit scale places each death category at roughly 5% of cells at baseline (about 85% live), with standard deviation 1 allowing baseline viability from very high to substantially reduced; slope means of 0 encode no assumed dose trend.

Where the death response is flat, this model returns a calibrated bound on the largest dose effect consistent with the data rather than a non-significant test. Model adequacy was assessed by posterior predictive checks for both models (**Figures S1-S2**).

### Decoupling

Here we compare the two readouts directly, asking whether metabolic activity falls by more than viability does at each dose: the signature of a sub-lethal effect. Metabolic suppression was assessed against cell death by comparing, per line and dose, the posterior relative metabolic activity M_ℓ_(d)/M_ℓ_(0) with the posterior relative viable fraction V_ℓ_(d)/V_ℓ_(0) (with V the live-category probability); the difference [1 - M_ℓ_(d)/M_ℓ_(0)] - [1 - V_ℓ_(d)/V_ℓ_(0)] summarises the excess of metabolic decline over viability loss, positive values indicating suppression without death.

### Inference

In this step we fit the models to the data and check that the fitting procedure behaved reliably before we read anything off it. Models were sampled with four chains of 2000 iterations after 2000 tuning iterations (8000 posterior draws), target acceptance 0.95, using the non-centred parameterisations above. Convergence was confirmed by the potential scale reduction factor (*R̂* ≤ 1.01 for all parameters) and effective sample sizes, with no divergent transitions (**Table S1**; trace plots in **Figures S3-S4**). Point estimates are posterior means and uncertainty is reported as 94% equal-tailed credible intervals throughout. Flow (death) was analysed at three biological replicates each for U87, HA and HUVEC; resazurin at three biological replicates (separate passages) per line, each with six technical wells; and BCA protein at three biological replicates per line. Analysis code and full model specifications are available at https://github.com/AlexFletcher/hird_2026_sublethal.

## RESULTS

### Low-level CO suppresses metabolic activity

Metabolic activity, measured by resazurin reduction, declined with CO dose in every cell line (**Figure 2**). The response was clearly non-linear: activity fell steeply over the lowest exposures and then levelled off from around 20 ppm upward, so that most of the effect was already present at concentrations at or below the occupational limit. By 20 ppm - the UK 8-hour workplace exposure limit - metabolic activity had fallen to between 0.57 and 0.64 of control across the four lines (HA 0.57 [0.47, 0.67], HUVEC 0.59 [0.49, 0.69], SH-SY5Y 0.58 [0.49, 0.71], U87 0.64 [0.53, 0.76]), and by 40 ppm to between 0.52 and 0.60 (**Table 2**). Beyond 40 ppm the curves were near-flat, with little further decline up to 120 ppm.

**Figure 2.**
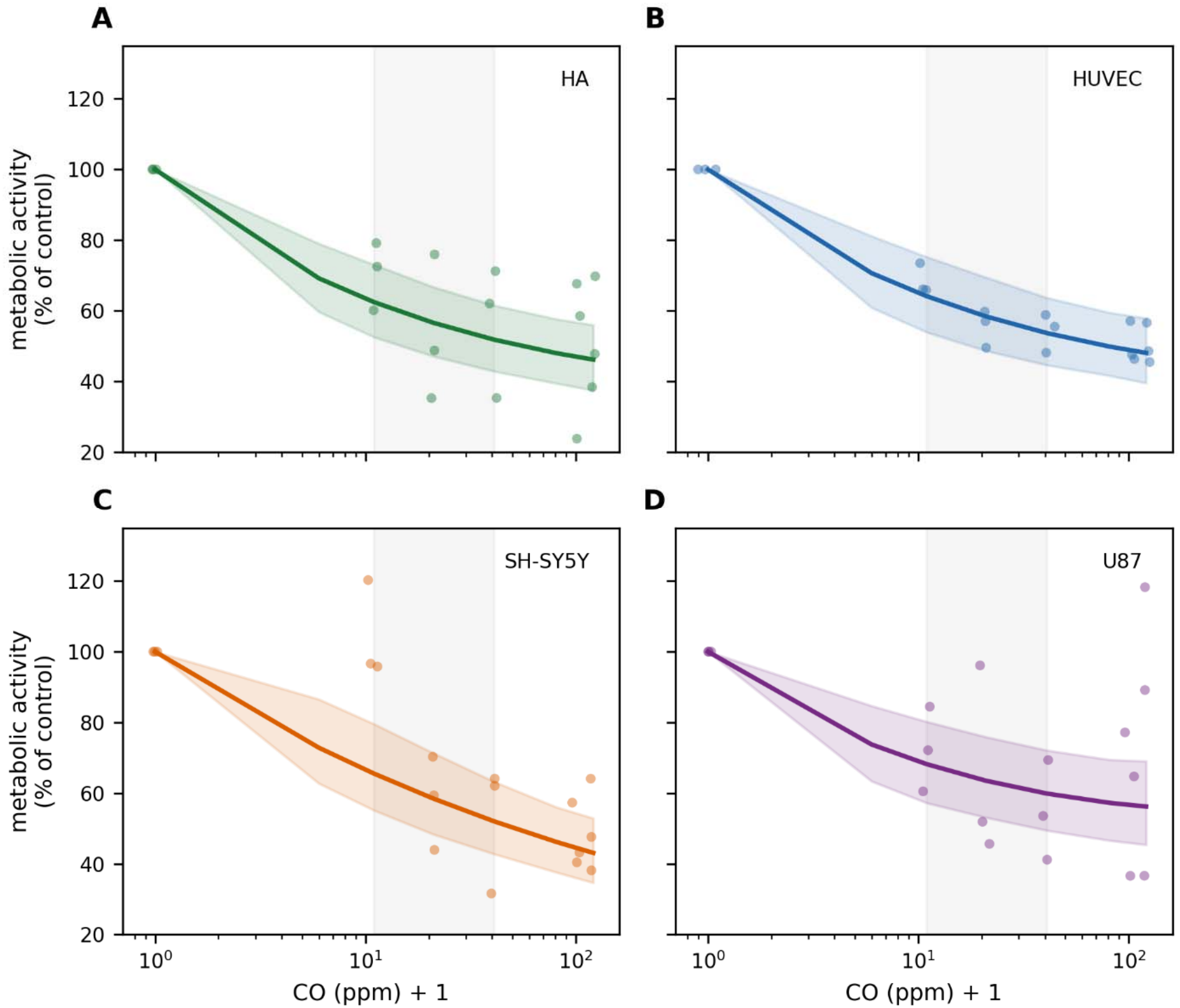
Low-level CO suppresses metabolic activity in all four cell lines. Resazurin metabolic activity, expressed relative to each line’s 0 ppm control, versus CO concentration (log scale, ppm + 1) for HA (**A**), HUVEC (**B**), SH-SY5Y (**C**) and U87 (**D**). Points are per-replicate values (with slight horizontal jitter for visibility); the solid line is the posterior mean and the shaded band the 94% credible interval from the hierarchical log-normal dose-response model. The shaded vertical region marks the 10-40 ppm band bracketing the 20 ppm occupational exposure limit; 400 ppm is excluded from the fit (see Results). n = 3 biological replicates per line. *Alt text:* Four panels, one per cell line, each showing metabolic activity declining to roughly half of control by 20-40 ppm, with raw replicate points scattered around the fitted curve and band.

**Table 2.**
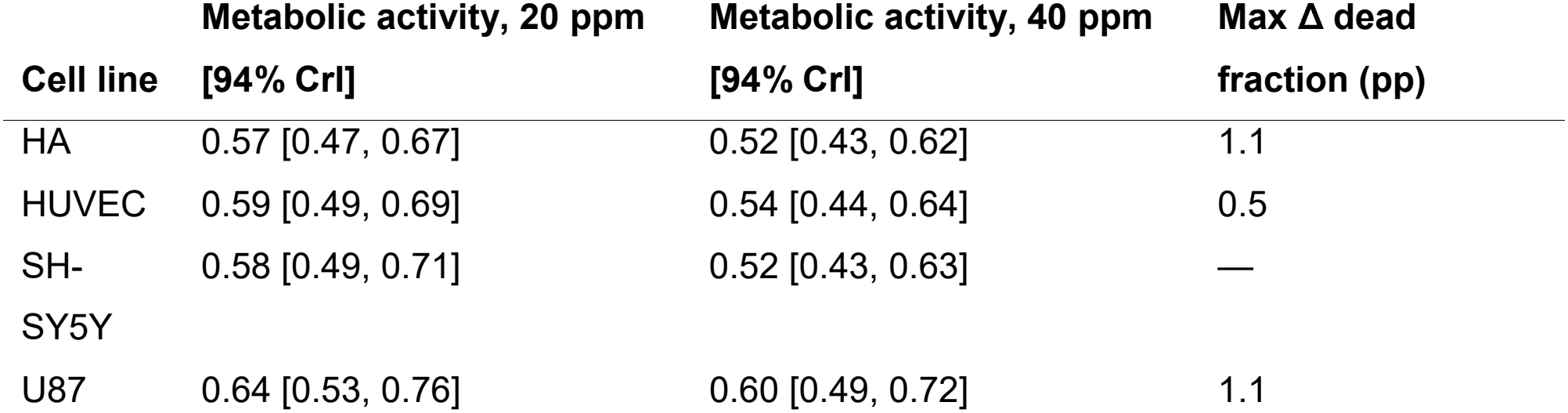
Posterior estimates of the CO dose-response, by cell line. Metabolic activity relative to the 0 ppm control at 20 and 40 ppm (posterior mean [94% credible interval]) from the hierarchical resazurin model, and the maximum change in the modelled dead fraction from control across the primary dose range (percentage points, pp) from the composition model. Death estimates are not available for SH-SY5Y (metabolic-only line).

| **Cell line** | **Metabolic activity, 20 ppm [94% CrI]** | **Metabolic activity, 40 ppm [94% CrI]** | **Max Δ dead fraction (pp)** |
|---|---|---|---|
| HA | 0.57 [0.47, 0.67] | 0.52 [0.43, 0.62] | 1.1 |
| HUVEC | 0.59 [0.49, 0.69] | 0.54 [0.44, 0.64] | 0.5 |
| SH-SY5Y | 0.58 [0.49, 0.71] | 0.52 [0.43, 0.63] | — |
| U87 | 0.64 [0.53, 0.76] | 0.60 [0.49, 0.72] | 1.1 |

The four lines behaved similarly despite their different origins: the primary astrocyte (HA) and endothelial (HUVEC) lines, the neuronal SH-SY5Y line and the transformed U87 line all showed the same saturating decline to roughly half of control, with U87 marginally the least sensitive.

That the effect appears across primary and transformed cells, and across astrocytic, neuronal and vascular types, suggests it is a general feature of these human cells rather than a peculiarity of one lineage. The 400 ppm condition was excluded from these estimates: it behaved anomalously across assays, with metabolic activity returning to or above control in the transformed lines (but not primary, see *Discussion*), and is therefore not part of the primary dose-response analysis.

### Apoptosis and viability are unchanged, and the assay is valid

Over the same exposures, cell death did not change with CO dose. In the three lines with a reliable flow readout (HA, HUVEC and U87), the four-quadrant Annexin V/PI composition and the overall viable fraction were flat across the whole ladder (**Figure 3**). Baseline viability differed between lines - from about 76% live in HUVEC to about 93% in HA - but within each line it was unchanged by CO. The fitted composition model placed a tight bound on any dose effect: across the sampled range the posterior dead fraction departed from its control value by at most about one percentage point in each line (HA 1.1, HUVEC 0.5, U87 1.1 percentage points; **Table 2**). The flat response is therefore an informative negative - a small, bounded effect - rather than an underpowered null.

**Figure 3.**
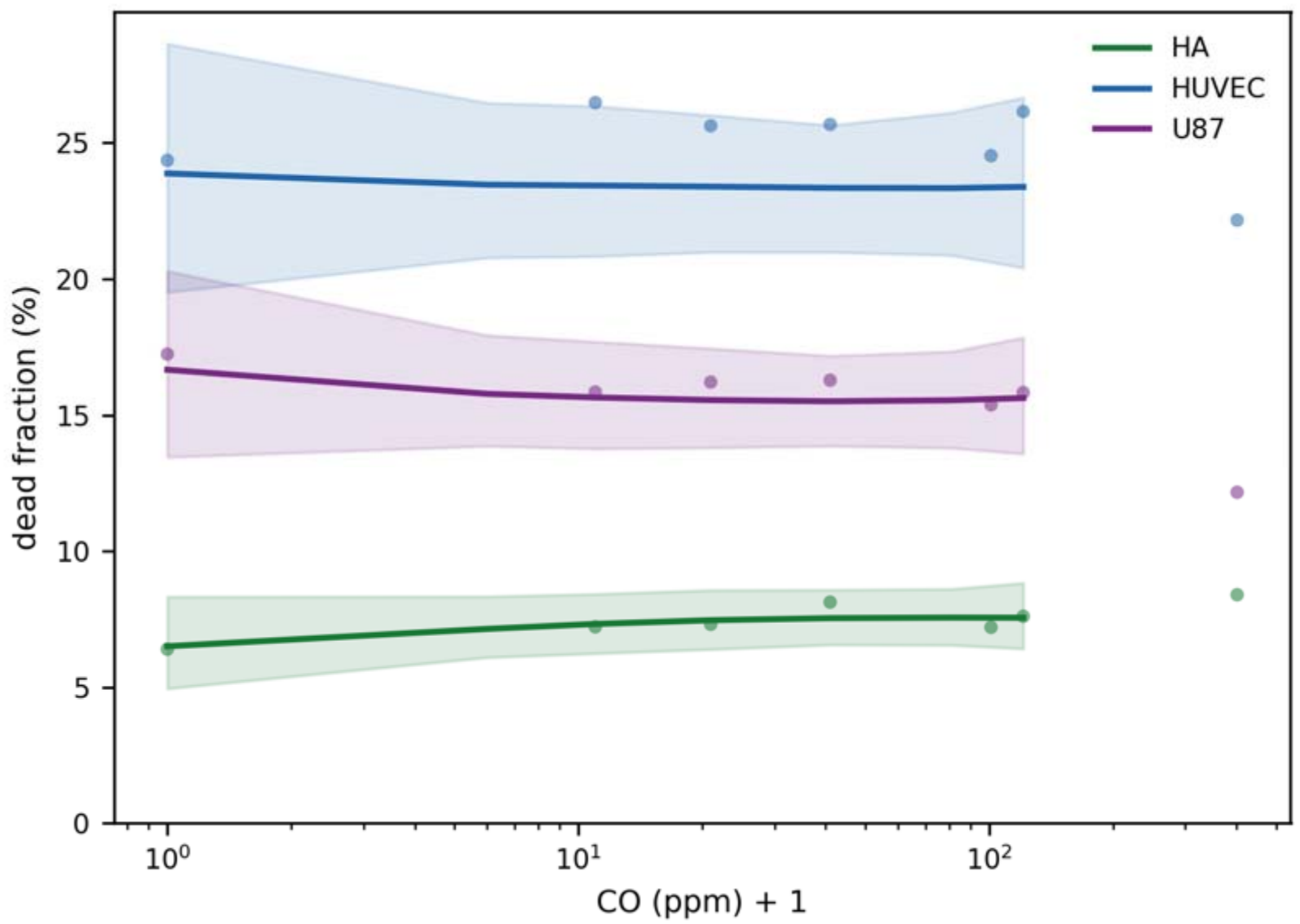
Cell death does not change with CO dose. Dead fraction (Annexin V/propidium iodide; % of gated cells) versus CO concentration for U87, HA and HUVEC (coloured by line). Points are the observed dead fraction (mean across biological replicates at each dose); lines are posterior means and shaded bands 94% credible intervals from the hierarchical Dirichlet-multinomial composition model. Across the sampled range the modelled dead fraction changes by at most ∼1 percentage point in each line (**Table 2**). SH-SY5Y is not shown: its flow readout showed high, dose-independent baseline death consistent with a harvest artefact (see Results) and it was retained as a metabolic-only line. Staurosporine positive controls confirmed that the assay detects death when present. n = 3 biological replicates per line. *Alt text:* Dead fraction plotted against CO dose for three cell lines, flat across the whole range, with points lying along near-horizontal fitted lines.

Two observations confirm that this reflects biology and not an insensitive assay. Staurosporine positive controls produced a strong shift of cells into the apoptotic and dead quadrants, showing that the assay detects death when it is present. SH-SY5Y, by contrast, was excluded from the death analysis: its flow readout showed high, dose-independent death even in the untreated control (around half the cells), a pattern that persisted on reanalysis and with a fresh vial of cells and is consistent with a harvest artefact in this fragile, aggregation-prone line rather than a response to CO. Since resazurin is read in-well without lifting the cells, the metabolic readout for SH-SY5Y is unaffected by this, and the line was retained as a metabolic-only line.

### Metabolic suppression is decoupled from cell death

Placing the two readouts side by side makes the dissociation explicit (**Figure 4**). In each of HA, HUVEC and U87, metabolic activity fell to roughly half of control across the dose range while the viable fraction held essentially constant - a fall of some 40–50% in metabolism set against a change in death of at most about one percentage point. The two readouts thus move independently over the same concentrations: low-level CO suppresses metabolic activity without a matching loss of viability. This decoupling is the central result of the study. It also means that a survival- or viability-based endpoint alone would register no effect at these concentrations, and so would miss a substantial change in cellular function.

**Figure 4.**
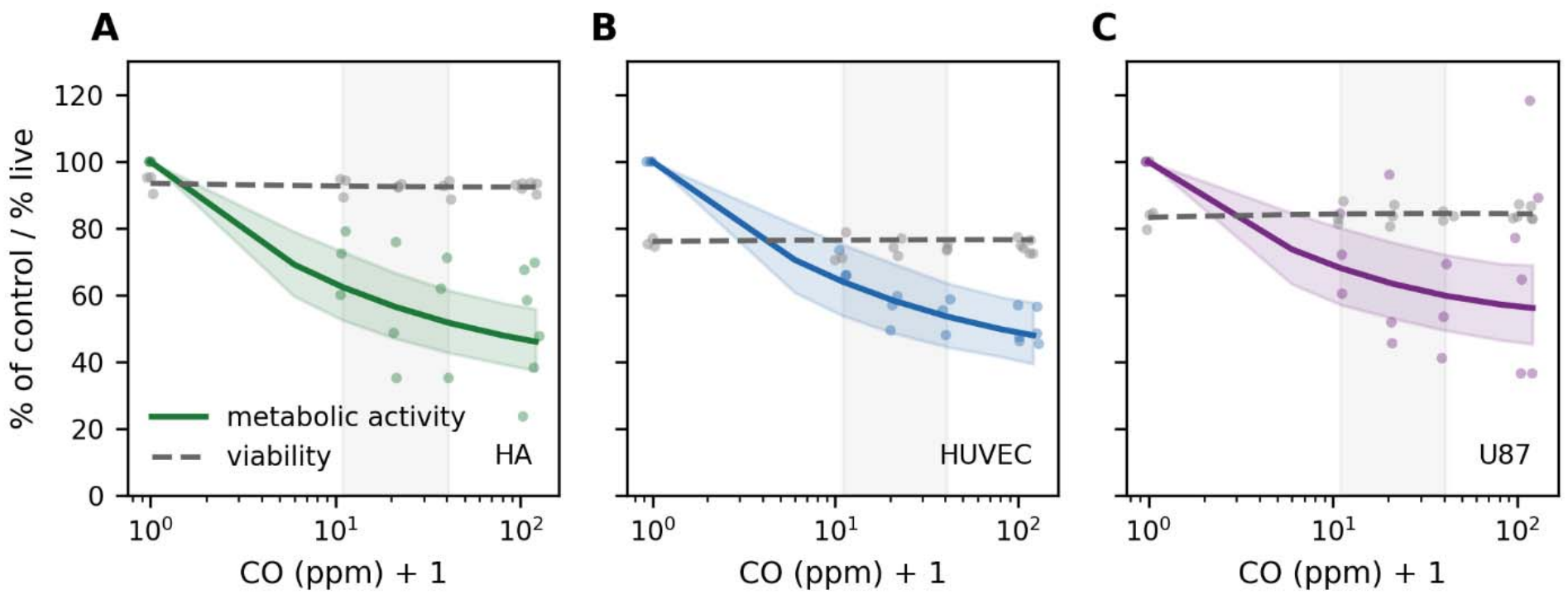
Metabolic suppression is decoupled from cell death. For HA (**A**), HUVEC (**B**) and U87 (**C**), metabolic activity (coloured; % of control) and viability (grey; % live cells) versus CO concentration. Coloured points are per-replicate metabolic values and grey points per-replicate live fractions; the coloured line and band are the posterior mean and 94% credible interval for metabolic activity, and the grey dashed line the modelled viability. In every line, metabolic activity falls to roughly half of control while viability remains essentially constant. n = 3 biological replicates per line. *Alt text:* Three panels, one per cell line, each with a falling coloured metabolic curve and scattered points set against a flat grey viability line.

### The metabolic decline is not explained by biomass or cell number

To separate suppression of per-unit metabolic activity from a simple loss of cells, total cellular protein was quantified by BCA assay across the dose range. Total protein was unchanged across dose (‘flat’) in all four lines, varying only within replicate scatter around the control value - if anything slightly higher at the upper doses in HUVEC - with no downward trend (**Figure 5A**). Because biomass did not fall while metabolic activity halved, activity expressed per µg protein still declined with CO, to approximately 40-50% of control by the upper primary doses (**Figure 5B**). Taken with the flat death readout, this indicates that the metabolic decline is a genuine reduction in activity per unit biomass rather than a consequence of fewer cells. Total protein does not by itself distinguish cell number from cell size, but the combination of unchanged protein and unchanged viability rules out cell loss as the explanation.

**Figure 5.**
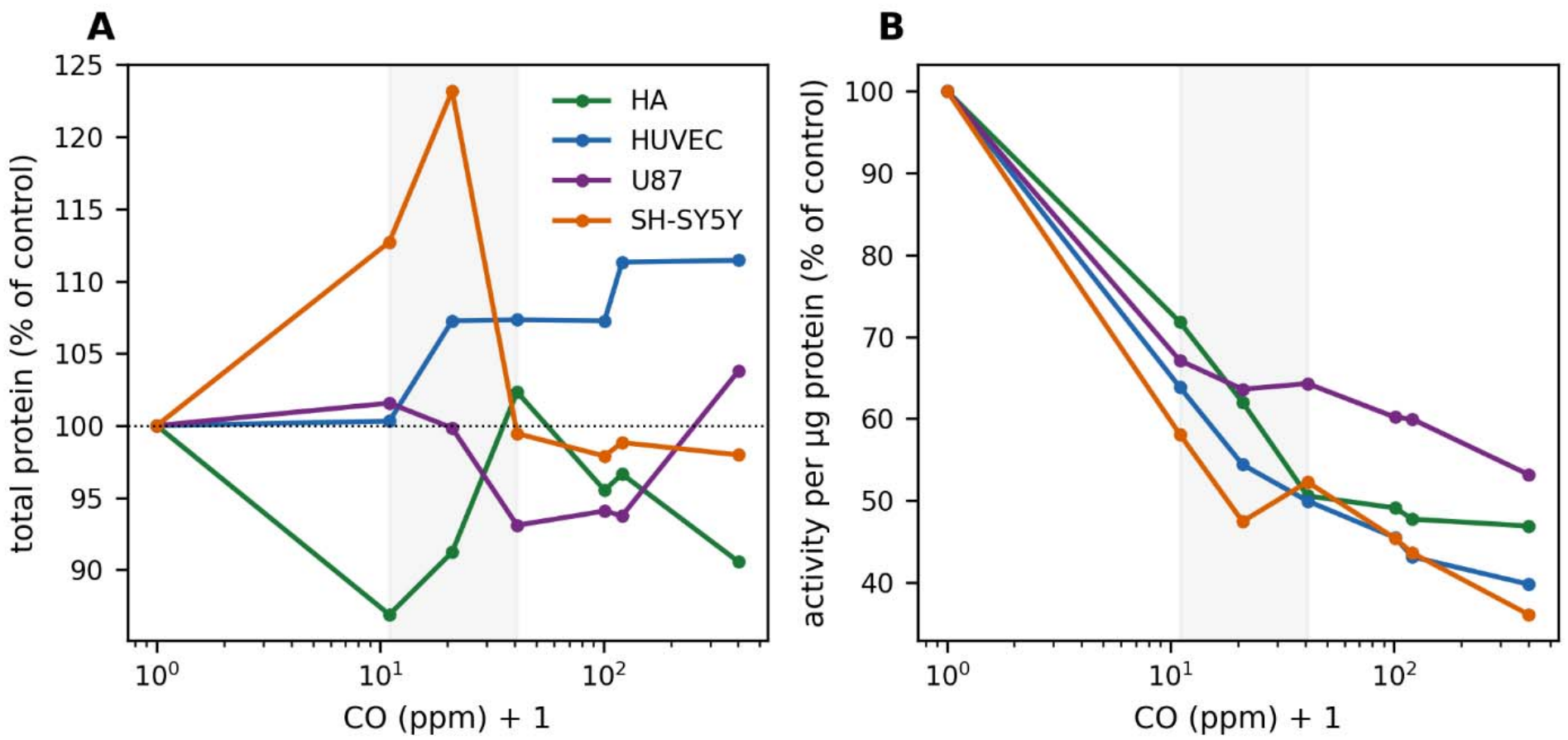
The metabolic decline is not explained by loss of biomass. (**A**) Total cellular protein (BCA assay; % of each line’s 0 ppm control) versus CO concentration for all four lines, showing no dose-dependent decline. (**B**) Metabolic activity expressed per µg total protein (% of control), which still falls with CO. Points and lines are per-dose means across biological replicates. Because total protein is unchanged while activity per µg protein declines, the metabolic effect reflects suppression of per-unit activity rather than fewer cells. The 400 ppm point in (**B**) uses the primary-range metabolic fit and is indicative only. *Alt text:* Two panels: total protein flat across CO dose for four lines (left); and metabolic activity per microgram of protein falling with dose (right). *Alt text:* Two panels — total protein flat across CO dose for four lines (left), and metabolic activity per microgram of protein falling with dose (right).

## DISCUSSION

Here we show that low-level CO suppresses metabolic activity in human brain-derived and vascular cells at concentrations near occupational exposure limits, without a corresponding change in cell death. Across the panel, CO reduced metabolic activity in a dose-dependent, saturating way - to 0.57-0.64 of control by 20 ppm and around half by 40 ppm - while apoptosis and viability were essentially unchanged, the modelled dead fraction moving by no more than about one percentage point. To our knowledge this is the first study to characterise the dose-response of human brain cells to CO across this low, occupationally relevant range. The main result is that metabolism and cell death are decoupled: cell survival is a poor sensor of low-level CO, and a metabolic readout reveals an effect that viability endpoints miss. Because the analysis models the whole dose-response, the flat death readout is a bounded estimate of the largest death effect consistent with the data rather than a simple failure to reach significance.

### Dose-response shape and prior work

The metabolic dose-response is saturating rather than linear: a steep fall across the lowest exposures that levels into a plateau. This is consistent with engagement of a saturable cellular target at low concentrations - the mitochondrial and redox targets discussed below (Almeida et al., 2015; Zuckerbraun et al., 2007) - and it is the kind of shape that condition-by-condition testing, which assumes a monotonic dose-response, can miss. Detecting it depends on modelling the full curve with a form that allows non-monotonic shapes, rather than comparing each treated condition with control in isolation.

We did not observe the low-dose cytoprotective, anti-apoptotic effect that CO is often reported to produce (Motterlini & Otterbein, 2010; Otterbein et al., 2000). This is not surprising: much of that work measures whether CO blunts an applied injury or apoptotic stimulus, rather than its effect on otherwise unchallenged cells, and it differs from the present study in cell type, in the single 24 h exposure, and in the use of nominal gas-phase delivery *in vitro*. The informative departure from monotonicity in our data is the divergence between metabolism and death with dose, not a protective dip in any one readout, and the results neither require nor exclude classical hormesis.

### A direct effect on mitochondrial metabolism

The simplest explanation for a suppression of metabolic activity that spares viability is a direct, sub-lethal action of CO on mitochondrial function. CO is known to bind the reduced haem of cytochrome c oxidase (complex IV) and, in cultured cells, can inhibit the enzyme and generate low levels of mitochondrial reactive oxygen species while cellular ATP is maintained (Zuckerbraun et al., 2007) - a partial engagement of the respiratory chain rather than the bioenergetic collapse seen at toxic exposures (Rose et al., 2017). We measured neither ROS nor respiration directly here (see *Future directions*). More broadly, CO modulates mitochondrial metabolism and redox state, with dose- and context-dependent effects on respiration, the tricarboxylic acid cycle and reductive capacity (Almeida et al., 2015), and it can stabilise HIF-1α (Chin et al., 2007), through which pseudo-hypoxic signalling might shift metabolism toward glycolysis. A dose-dependent fall in resazurin reduction with viability held constant fits CO acting on this mitochondrial and metabolic axis at low, sub-lethal concentrations.

We are cautious about where the effect acts, but confident about what changes. Resazurin reduction reflects both mitochondrial and cytosolic reductases and cannot be localised to complex IV, so a glycolytic or broader redox shift would give a similar signal; we therefore describe a metabolic effect and treat mitochondrial dysfunction as a hypothesis for direct respirometry to test. What the data do establish is that the effect is a real reduction in per-unit activity rather than a loss of cells. The resazurin signal depends on both the number of active cells and their per-cell activity; the decoupling from death already rules out signal lost through cell death, and the protein normalisation closes the gap, since total protein is unchanged across dose in all four lines (if anything slightly higher at the top doses in HUVEC) while activity per µg protein falls. Reduced proliferation therefore cannot account for the decline. Direct measurements of respiration, and of HIF-1α, would test whether the suppression is specifically mitochondrial and whether a pseudo-hypoxic component contributes.

### The 400 ppm response

The 400 ppm condition behaved anomalously across assays - metabolic activity rose back to or above control in the transformed lines, with instability in the flow readout - and was excluded from the primary analysis. Two explanations are possible. One is technical: at extreme cytotoxicity, gating and compensation break down, autofluorescence rises and staining can saturate, any of which could distort the readouts (Costarizza et al., 2021). The other is biological: CO-induced functional hypoxia driving HIF-mediated proliferation in the hypoxia-adapted transformed lines, offsetting death and inflating the metabolic signal (O’Brien et al., 2000; Rampersad, 2012). A simpler reading is also possible, however - a hypoxic glycolytic or reductive shift can raise resazurin reduction without any increase in cell number, and the flat total protein across dose in the cancer lines fits this better than proliferation. The present data cannot separate these possibilities, so we draw no conclusions from the 400 ppm point and leave it for future work.

### Cell-type differences

Metabolic suppression was present in both transformed and primary cells and was most consistent in the primary lines (HA and HUVEC), while the 400 ppm upturn was confined to the transformed lines; with few lines per lineage, these patterns are interpreted cautiously. The clearest contrast is the lineage-matched one between U87 and primary astrocytes, and the presence of the effect in primary, non-transformed cells argues that it is not an artefact of transformed metabolism. The response of endothelial cells (HUVEC) is notable given CO’s established vascular biology (Motterlini & Otterbein, 2010).

### Relevance to low-level exposure

The metabolic effect is already substantial within the 10-40 ppm range, which brackets the UK long-term workplace exposure limit of 20 ppm (8 h time-weighted average, Health and Safety Executive. (2020)) and lies within the concentrations encountered in polluted or smoke-exposed environments (Penney et al., 2010; Place et al., 2025). That a measurable, dose-dependent effect on human brain and vascular cells appears at these low, regulation-relevant concentrations is the finding of most direct public-health interest, and it sits alongside evidence that comparable low-level exposures alter human brain function *in vivo* (Bendell et al., 2020; Wilson & Herigstad, 2024). It also has a methodological implication for hazard assessment: because the effect is on metabolism and is decoupled from viability, death- and viability-based endpoints will under-detect it, and metabolic readouts may be more sensitive markers for identifying and monitoring low-level CO effects.

These points concern hazard identification, not risk quantification. The exposures are nominal gas-phase concentrations applied to cultured cells over a single 24 h period, with no carboxyhaemoglobin compartment, so the *in-vitro* concentrations cannot be equated with inhaled-air exposures or a human dose-response; the results speak to mechanism and plausibility rather than to a threshold for risk.

### Limitations

Several limitations qualify these findings. Exposures are nominal gas-phase concentrations: the delivered dose was not characterised, and with no haemoglobin compartment *in vitro* and CO’s low aqueous solubility, the concentration reaching the cells is likely below the nominal value; so the metabolic effect may occur at even lower exposures than reported. The single 24 h timepoint, a scope choice, leaves kinetics and chronic effects unaddressed.

Resazurin alone cannot distinguish fewer cells from lower per-cell activity, but the BCA normalisation addresses this: total protein was flat across dose, so the decline reflects per-unit suppression rather than cell loss. Two caveats remain: protein does not separate cell number from cell size, and BCA assumes CO does not itself alter per-cell protein content (e.g. by suppressing translation), which we did not test; direct cell counts would resolve both. For the flow data, pooling all fractions at harvest (supernatant, wash and trypsinised cells) retained detached dead cells, so the flat death readout is not an artefact of cell loss, and resazurin, read in-well, is likewise unaffected. Cross-line comparisons use within-line fold-changes because reagent and signal scales differed between plate sets. Finally, the panel is modest: few lines, some lineages represented once, SH-SY5Y metabolic-only, primary-plate blanks from two wells, and no cell-line authentication; and transformed, immortalised cells in 2D are imperfect proxies for brain tissue.

### Future directions

Several questions follow. The most immediate is to separate reduced proliferation from genuine per-cell suppression through the cell-number and protein normalisation now under way. Direct mitochondrial assays - oxygen consumption and membrane potential - would test the respiration hypothesis, and HIF-1α or other hypoxia-pathway readouts would probe the pseudo-hypoxic contribution and the 400 ppm response. Measuring mitochondrial and total cellular reactive oxygen species (e.g. MitoSOX and DCFDA) would test whether the redox signalling implicated in CO’s low-dose actions contributes to the metabolic effect. Time-course and repeated or longer exposures would address chronic relevance, and a broader, authenticated panel including proliferation markers and differentiated neuronal models would strengthen generalisability. Ultimately, these *in-vitro* findings should be connected to *in-vivo* and neurocognitive endpoints (Bendell et al., 2020; Matias et al., 2024).

## Conclusion

Low-level CO suppresses metabolic activity in human brain-derived and vascular cells at concentrations near occupational exposure limits, without a corresponding loss of viability. The effect matters for two reasons. Biologically, it locates the vulnerability of these cells in their metabolic function rather than their survival; if it translates *in vivo*, the brain and vasculature may bear functional metabolic costs from CO at everyday exposure levels (in polluted air, tobacco smoke, and the workplace) well below those that threaten cell survival.

Methodologically, it shows that detecting such effects depends on measuring metabolism alongside death and on a dose-response analysis that does not assume monotonicity, without which a real effect can read as a null; this argues for metabolic endpoints as more sensitive markers of low-level CO than survival-based measures, and for re-examining ‘no-effect’ conclusions that rest on viability alone. Establishing the mechanism is the priority for future work, with mitochondrial respirometry and HIF-1α measurements the natural next step.

## SUPPLEMENTARY MATERIAL

**Table S1.** Markov chain Monte Carlo convergence summary. Posterior mean, standard deviation, 94% equal-tailed credible interval (3rd–97th percentile), Monte Carlo standard error, effective sample size (bulk and tail) and the split-*R̂* statistic for every parameter of the metabolic (resazurin) and composition (Dirichlet–multinomial) models. Estimates are from four independent chains of 2,000 post-warm-up draws each (2,000 tuning iterations, target_accept = 0.95). All parameters satisfied *R̂* ≤ 1.01$ (resazurin max 1.000; composition max 1.010, for the concentration parameter *ϕ*), with no divergent transitions. Minimum bulk effective sample size was 635 (*ϕ*); all population-level mean and dose-response coefficients exceeded 3,000.

**Figure S1.**
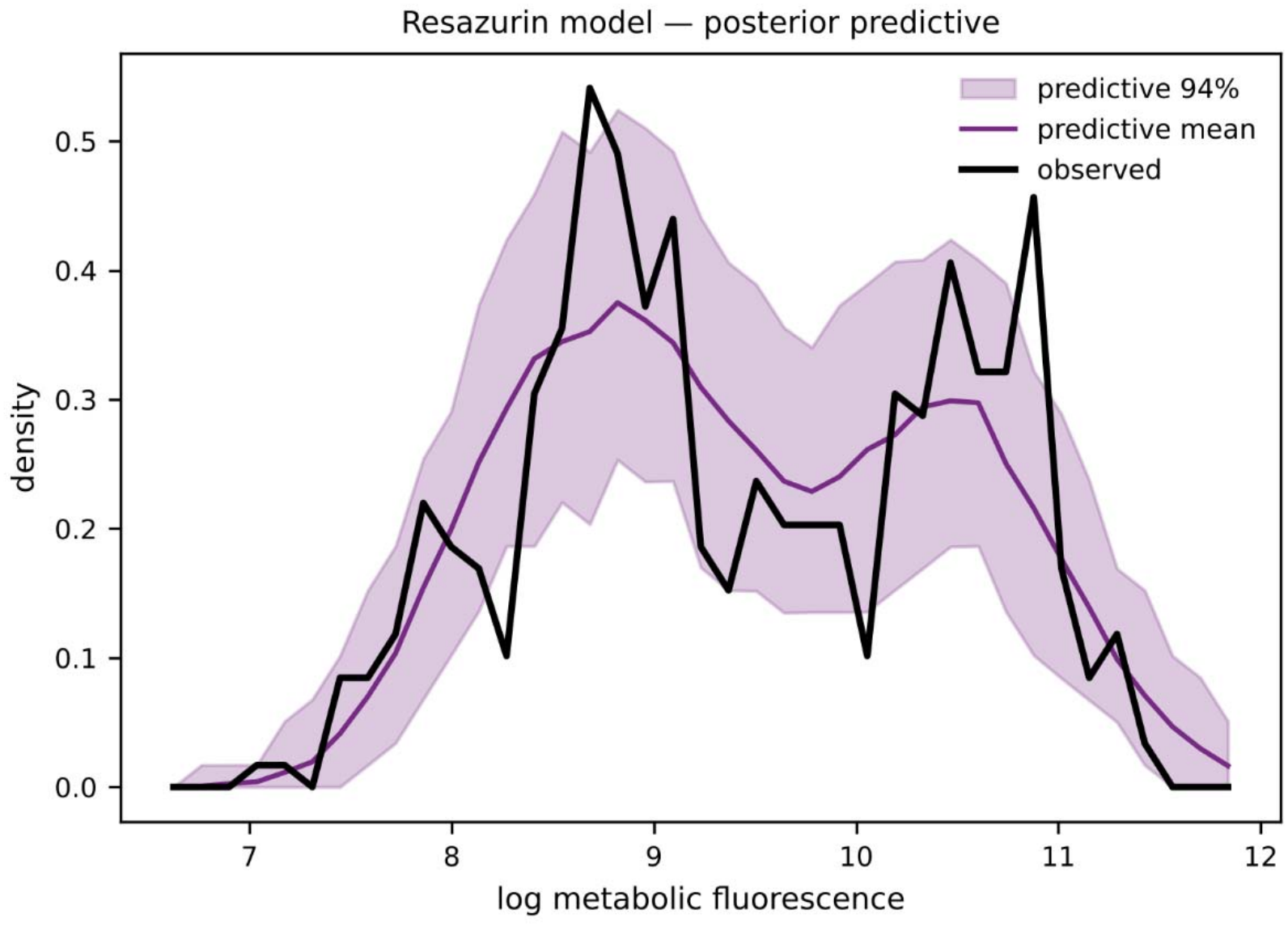
Posterior predictive check for the metabolic model. Empirical density of the observed natural-log metabolic fluorescence pooled across all cell lines, doses and wells (black), overlaid on the posterior predictive mean (purple line) and 94% posterior predictive interval (shaded). The observed density, including its bimodal shape (which reflects between-line differences in baseline fluorescence), lies within the predictive band throughout, indicating the log-normal dose-response model reproduces the scale and spread of the data. *Alt text:* One panel — density per log metabolic fluorescence

**Figure S2.**
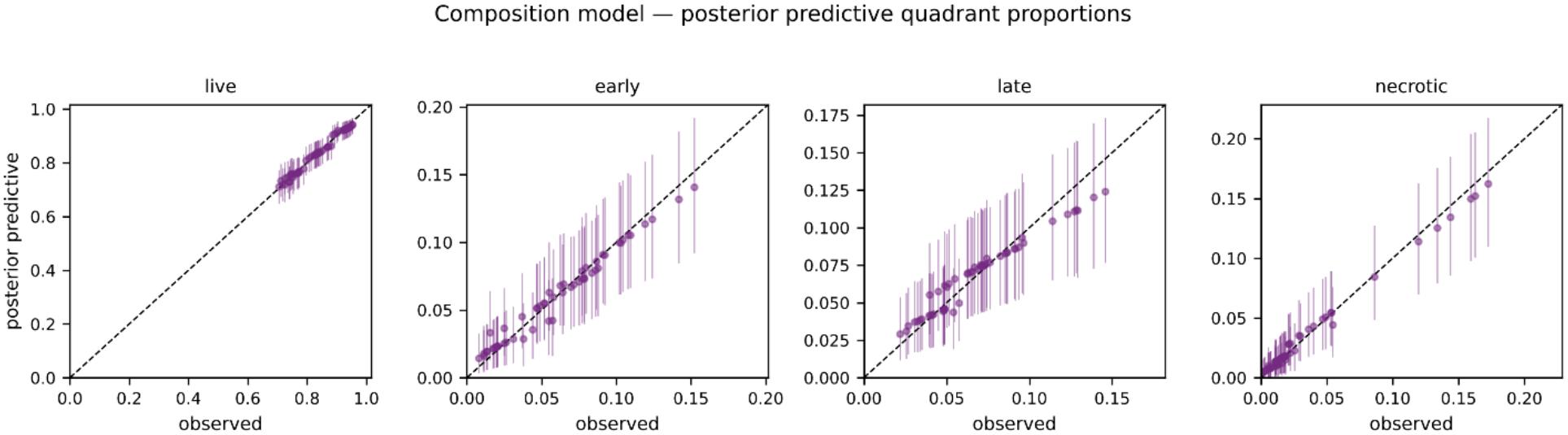
Posterior predictive check for the composition model. Observed versus posterior predictive proportion for each apoptotic/necrotic quadrant (live, early apoptotic, late apoptotic, necrotic), with one point per cell line x dose x biological replicate. Points show the posterior predictive mean and vertical bars the 94% equal-tailed credible interval; the dashed line is the 1:1 identity. Predicted proportions track observed proportions across all four quadrants and across the full range of each category, with interval coverage close to nominal, indicating the Dirichlet–multinomial model captures both the central tendency and the dispersion of the flow cytometry composition. *Alt text:* Four panels — observed versus posterior predictive proportion for each apoptotic/necrotic quadrant, from right to left: live, early apoptotic, late apoptotic, necrotic

**Figure S3.**
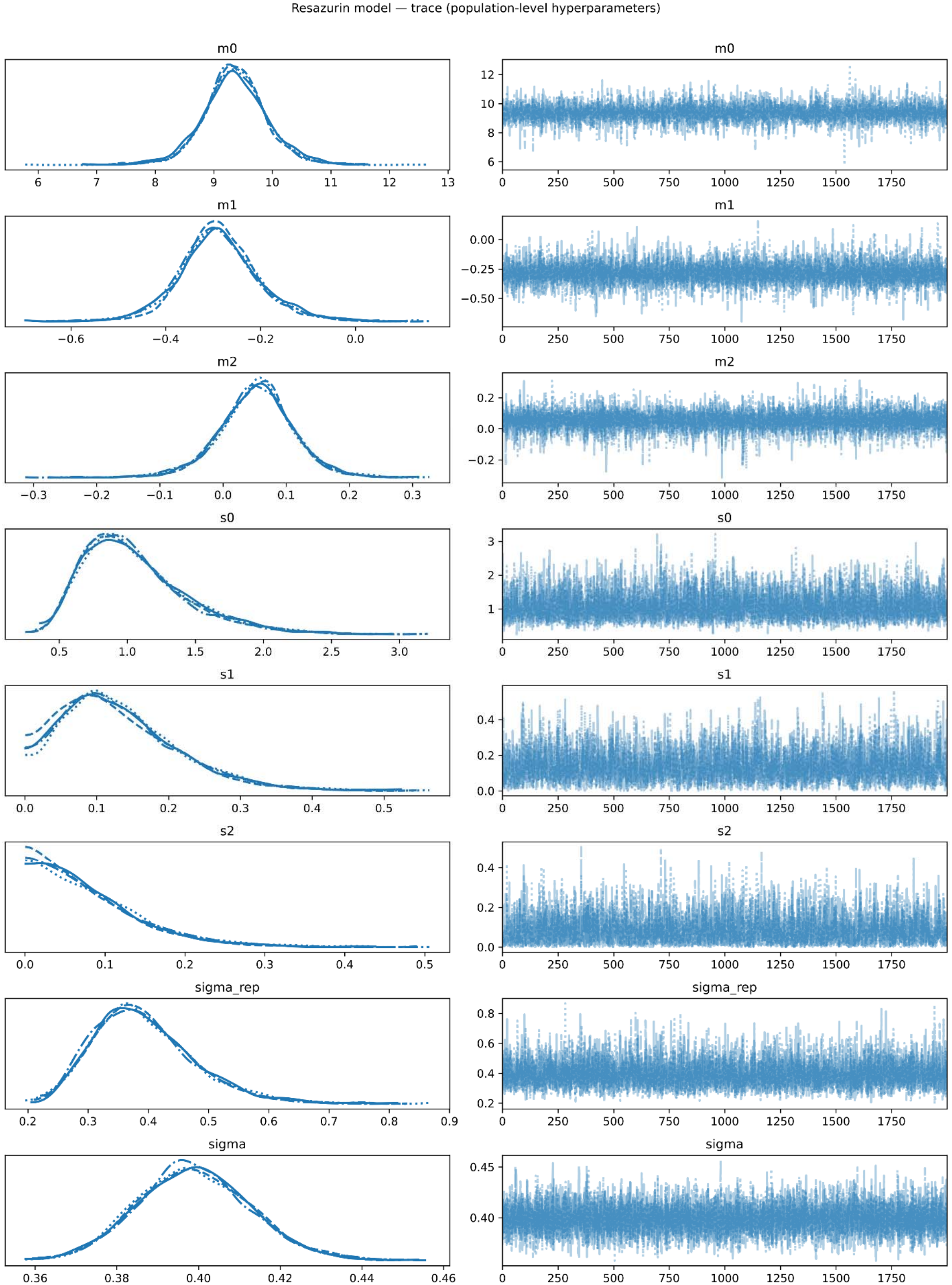
Trace plots for the metabolic model hyperparameters. For each population-level parameter - the mean baseline (0 ppm) log-activity (m_0_), linear (m_1_) and quadratic (m_2_) dose coefficients; the between-line standard deviations of those three terms (s_0_, s_1_, s_2_); the replicate-offset standard deviation (σ_rep_); and the residual well-level standard deviation (σ) the left panel shows the kernel density per chain and the right panel the sampled value against iteration, for all four chains. Chains are stationary, well mixed and mutually overlapping, consistent with the R̂ and effective sample sizes in **Table S1**. *Alt text:* trace plots for metabolic model hyperparameter showing dose coefficients, between-line standard deviations, replicate-offset standard deviation and residual well-level standard deviation.

**Figure S4.**
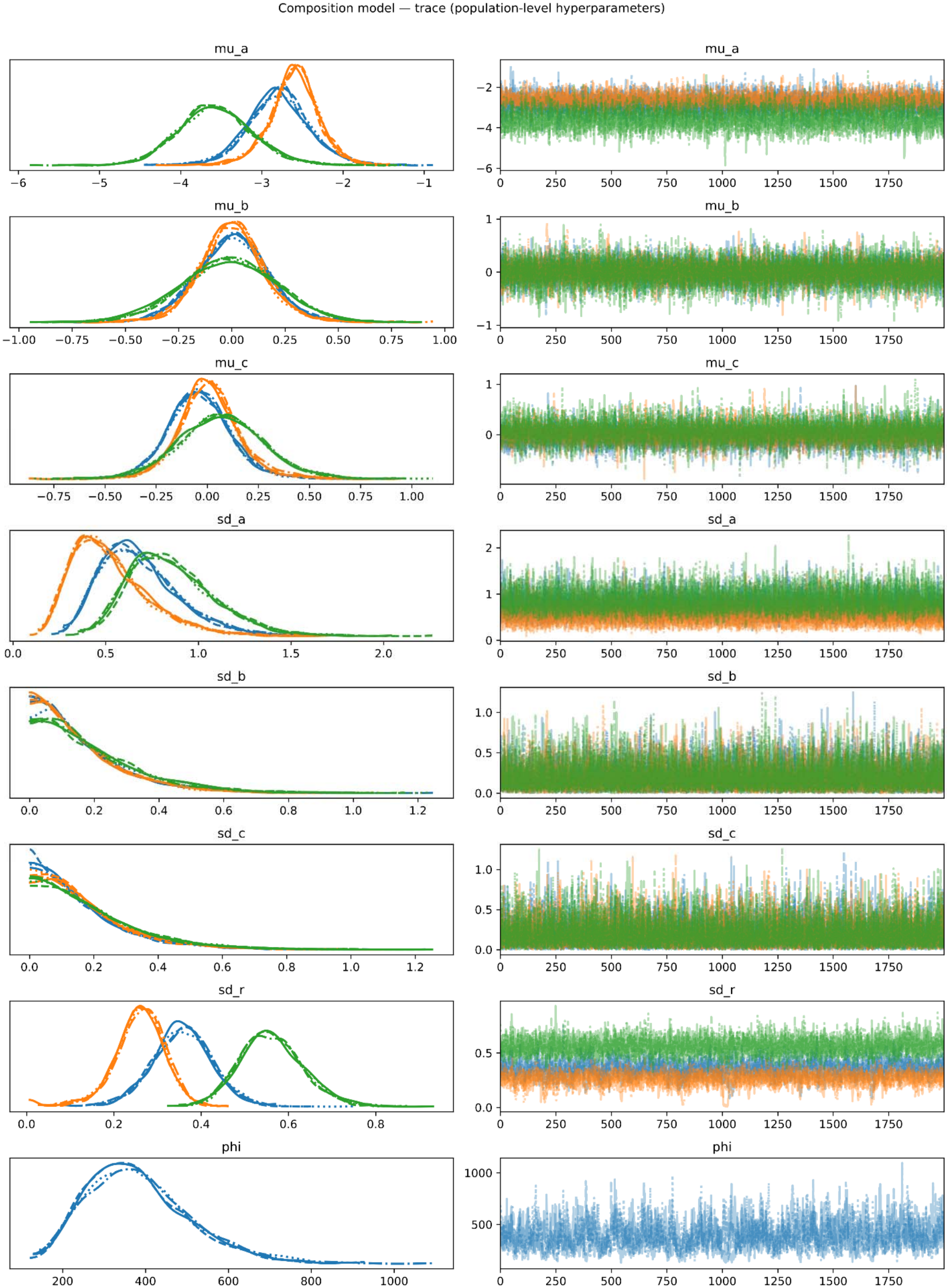
Trace plots for the composition model hyperparameters. As **Figure S3**, for the population-level parameters of the Dirichlet–multinomial model: the mean intercept ( ), linear ( ) and quadratic ( ) dose coefficients on the logit scale (shown per non-reference category: early apoptotic, late apoptotic, necrotic); their between-line standard deviations ( , , ); the replicate-offset standard deviation ( ); and the concentration parameter ( ). All chains are stationary and overlapping; , the lowest-ESS parameter, mixes well, its marginally higher reflecting only the heavy right tail of its posterior. *Alt text:* trace plots for composition model hyperparameters

**Figure S5.**
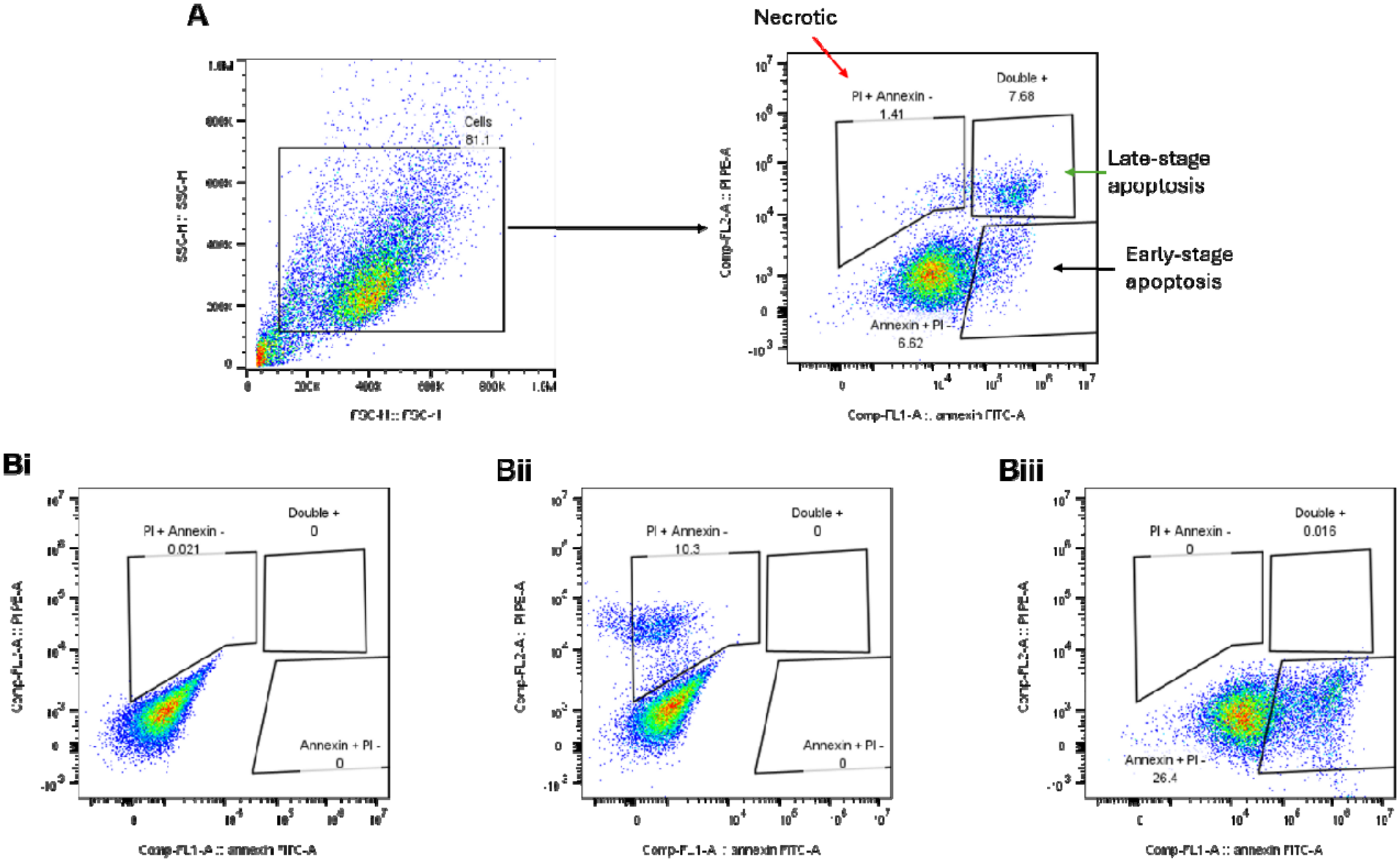
Representative flow cytometry gating strategy and control samples used for Annexin V/propidium iodide (PI) analysis. (A) Gating strategy used to isolate the cellular population from debris and to define the Annexin V-positive, PI-positive, and Annexin V/PI double-positive populations. (B) Representative control samples used to establish gating parameters: (Bi) unstained control, (Bii) PI-only control, and (Biii) Annexin V-only control. These controls were used to determine fluorescence thresholds and compensation settings for accurate discrimination of viable, apoptotic, and necrotic cell populations. *Alt text:* flow cytometry plots showing gating strategy (two panels) and control samples (three panels)

**Figure S6.**
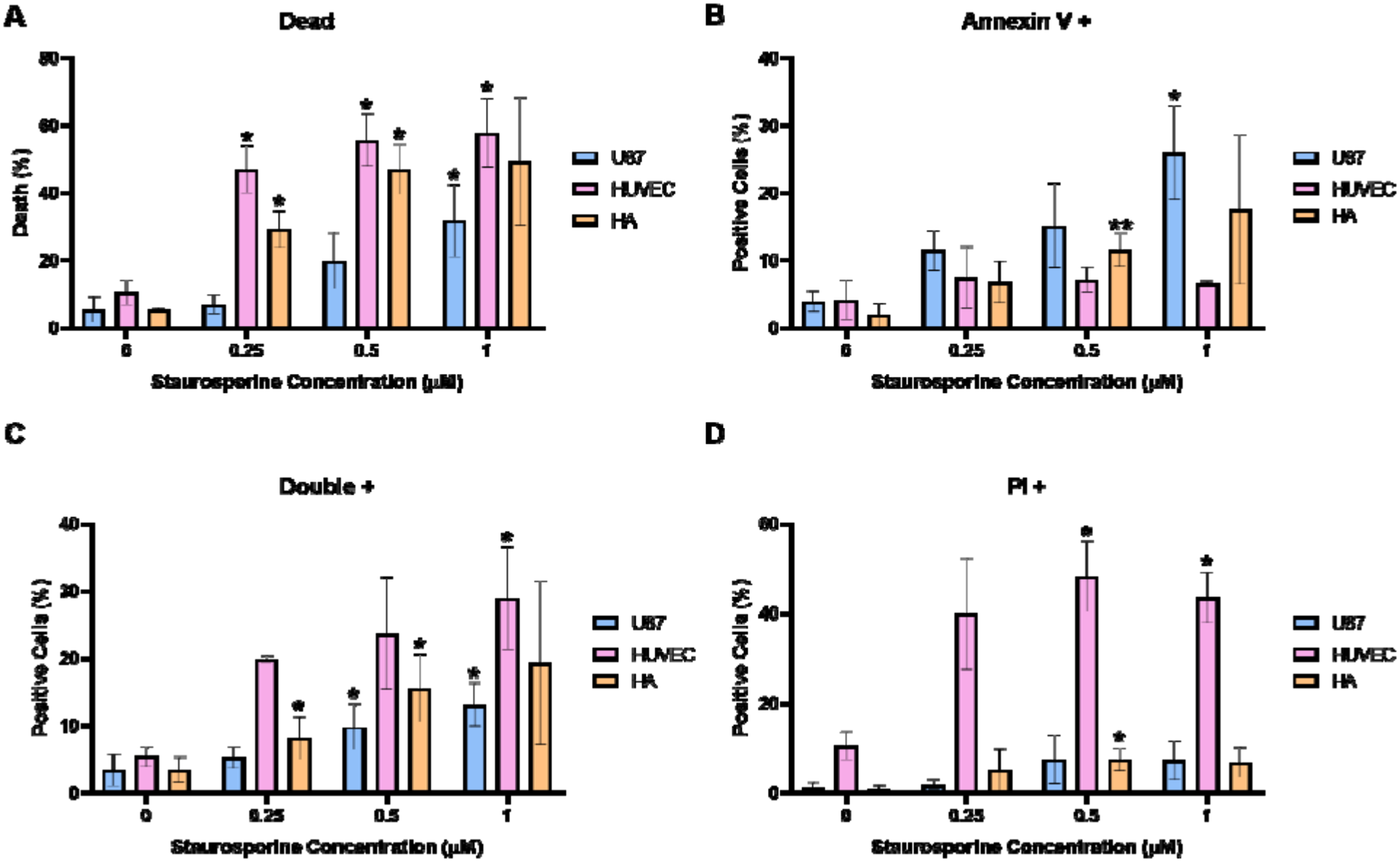
Staurosporine-treated positive controls for apoptosis in U87, HUVEC, and HA cell lines following Annexin V/propidium iodide (PI) staining. Data is presented as mean percentages from *n* = 3 independent experiments. **(A)** Percentage of total dead cells in each sample. **(B)** Percentage of Annexin V-positive/PI-negative cells, representing early apoptotic cells. **(C)** Percentage of Annexin V-positive/PI-positive cells, representing late apoptotic or secondary necrotic cells. **(D)** Percentage of Annexin V-negative/PI-positive cells, representing necrotic cells. Visualisation and statistical analysis via Prism Version 10 (GraphPad, Dotmatics). Significance is indicated by asterisks (*\** < 0.05, **\*\*** < 0.005); absence of an asterisk denotes no statistically significant difference. *Alt text:* four bar charts showing staurosporine positive control data for U87, HUVEC and HA cell lines

**Figure S7.**
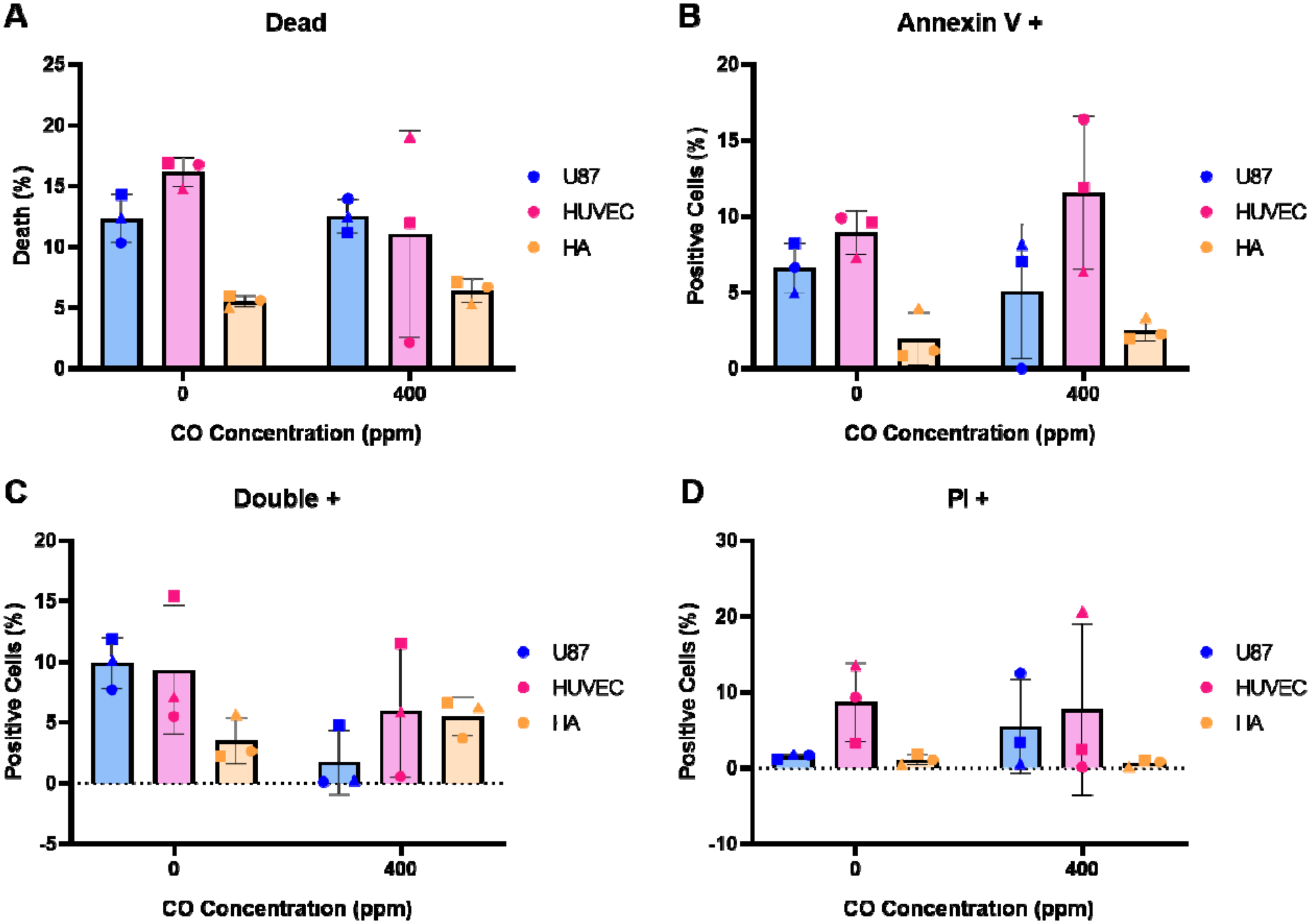
Flow cytometric analysis of Annexin V/propidium iodide (PI) staining U87, HUVEC and HA cell lines following exposure to 0 ppm and 400 ppm treatment. Percentages of cells within each Annexin V/PI staining population are shown, with intermediate exposure concentrations omitted for clarity. Each replicate is matched with the same symbol; circle; replicate 1, square; replicate 2; triangle; replicate 3. **(A)** Percentage of total dead cells in each sample. **(B)** Percentage of Annexin V-positive/PI-negative cells, representing early apoptotic cells. **(C)** Percentage of Annexin V-positive/PI-positive cells, representing late apoptotic or secondary necrotic cells. **(D)** Percentage of Annexin V-negative/PI-positive cells, representing necrotic cells. Data are presented as percentages of the total cell population for each cell line and treatment condition. Visualisation and statistical analysis via Prism Version 10 (GraphPad, Dotmatics). Significance is indicated by asterisks (*\** < 0.05, **\*\*** < 0.005); absence of an asterisk denotes no statistically significant difference. *Alt text:* four bar charts showing flow cytometric analysis for U87, HUVEC and HA cell lines.

## Acknowledgements

The authors thank Dr Celine Souilhol for her generous help with laboratory training and support, and Jerome Smith and Susan Campbell for their support with the Human Astrocyte cell line.

Generative AI (Anthropic’s Claude) was used to assist with editing the manuscript text and with writing and documenting the statistical analysis code. All AI-assisted text and code were reviewed, verified and edited by the authors, who take full responsibility for the content and conclusions of the work.

## Ethics approval

This study used commercially sourced human cell lines (U87-MG, SH-SY5Y) and commercially sourced primary human cells (human astrocytes; human umbilical vein endothelial cells), and did not involve human participants, identifiable human data, or animals. Ethical approval was obtained (Sheffield Hallam University ethics committee; ID: ER73150475).

## Data availability

The data underlying this article, together with the analysis code, are available on GitHub at https://github.com/AlexFletcher/hird_2026_sublethal. All diagnostics (**Table S1**, **Figures S1-S4**) can be regenerated with the “--diagnostics” option of the analysis script.

## CRediT authorship contribution statement

**Megan Hird:** Conceptualization, Methodology, Validation, Investigation, Data Curation, Writing – Original Draft. **Prachi Stafford:** Conceptualization, Methodology, Validation, Resources, Supervision. **Alexander G. Fletcher:** Conceptualization, Methodology, Software, Formal analysis, Data Curation, Visualization, Supervision. **Mari Herigstad:** Conceptualization, Methodology, Resources, Writing – Original Draft, Supervision, Project administration, Funding acquisition.

